# The genome of the reef-building coral *Pocillopora tuahiniensis* from Mo’orea, French Polynesia

**DOI:** 10.64898/2026.12.10.772932

**Authors:** Jill Ashey, Samuel J. White, Steven B. Roberts, Hollie M. Putnam

## Abstract

Reef-building corals form the structural foundation of biodiverse marine ecosystems, yet many species exhibit cryptic diversity that complicates conservation and research efforts. Among these, the recently described species of *Pocillopora* found across the South Pacific *Pocillopora tuahiniensis*, currently lacks a high-quality reference genome. Here, we present the *de novo* assembly and annotation of both the nuclear and mitochondrial genomes of *P. tuahiniensis* from Mo’orea, French Polynesia. The mitogenome was assembled as a 15,614 bp sequence encoding 12 protein-coding genes, three tRNAs, and two rRNAs. The assembled nuclear genome is 356 Mb across 1,584 contigs, with a contig N50 of 568.7 kb and 39.0% repeat content. The structural annotation identified 27,081 protein-coding genes, with 77.2% receiving functional annotation. Additionally, 127 rRNAs and 2,179 tRNAs were identified in the genome. Benchmarking Universal Single-Copy Orthologs (BUSCO) evaluation demonstrated ∼97.2% completeness (91.1% single, 5.1% duplicated, 1.0% fragmented, 2.7% missing). This high-continuity *P. tuahiniensis* nuclear genome is a valuable resource that will facilitate research into cryptic species complexes and lineage-specific adaptations within the ubiquitous Indo-Pacific genus *Pocillopora*.

## Introduction

Understanding the genomic architecture of reef-building corals is essential for predicting how these foundational species and the ecosystems that they support will respond to rapid environmental change [1,2]. High-quality reference genomes provide a critical framework for identifying the genetic basis of key adaptive traits, such as thermal tolerance and phenotypic plasticity [2,3]. However, reference genomes remain unavailable for many coral species, forcing researchers to rely on those of closely related taxa, which can obscure key evolutionary divergences and species-specific adaptive signatures.

*Pocillopora* is a foundational genus of corals found across the Indo-Pacific [4], yet it represents a long-standing taxonomic challenge due to its extensive cryptic diversity [5–7]. In Mo’orea, French Polynesia, recent genomic and mitochondrial evidence have identified *Pocillopora tuahiniensis* (Figure 1) as a separate species, formerly obscured within *P. verrucosa* and *P. meandrina* [8]. Despite its close phylogenetic relationship to other *Pocillopora* lineages, *Pocillopora tuahiniensis* exhibits a unique genetic identity [8] and occupies a distinct ecological niche in Mo’orea [9]. Further, it displays distinctive physiological [10,11], symbiotic [9,11], and molecular [12] signatures. The lack of a high-quality reference genome for this newly recognized species constrains the ability to investigate the genomic mechanisms underlying its speciation, ecological differentiation, and adaptive potential.

**Figure 1.**
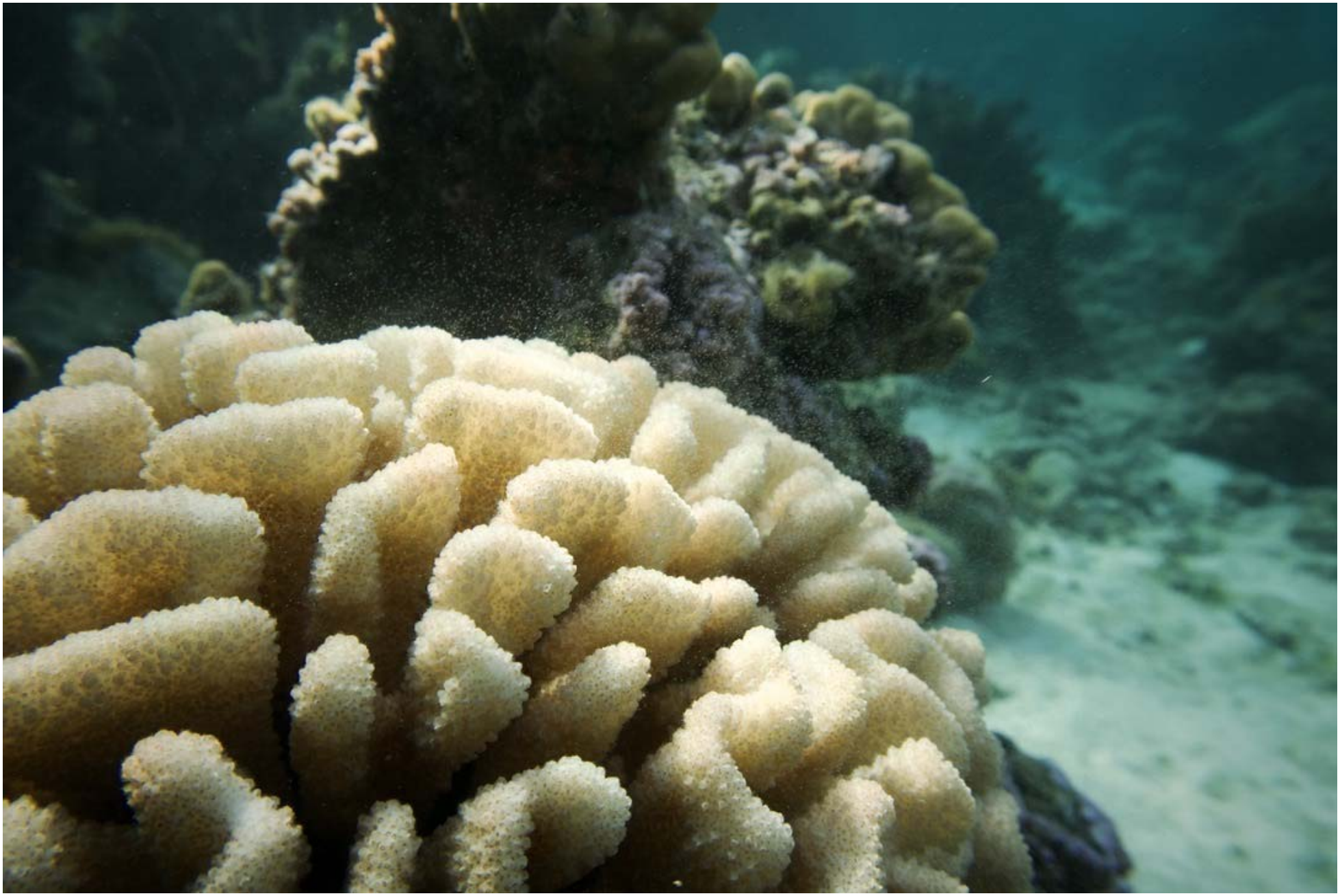
Photo of *Pocillopora tuahiniensis* from Mo’orea, French Polynesia. Photo by Pierrick Harnay.

Here, we present the sequencing, assembly, and annotation of the *Pocillopora tuahiniensis* genome of adult tissue from Mo’orea, French Polynesia. Utilizing PacBio long-read HiFi and short-read Illumina sequencing, we generated a highly contiguous assembly and annotation of the host nuclear genome and mitochondrial genome. We release these data as a publicly available, open-access resource to provide critical genomic information for future research into coral adaptation and resilience.

## Methods

### Sample collection and species validation

Sample collection followed protocols established in [11,12]. On October 30, 2020, a 2 cm biopsy was collected using bone clippers from a tagged *P. tuahiniensis* colony at the Matotia site (17.47687203°S 149.805937°W) in Mo’orea, French Polynesia for genomic sequencing. The fragment was snap-frozen in liquid nitrogen and transported to the University of California Berkeley Richard B. Gump South Pacific Research Station, where a 0.5 cm^2^ subsample was transferred to 600 µL of DNA/RNA Shield (Zymo CAT R1100-250) and stored at −40°C until further processing.

Additional samples for RNA sequencing (RNA-seq) were collected with the same methods from five colonies at the Matotia site (17.47687203°S 149.805937°W) and five colonies from the Orovau site (17.48763°S 149.88742°W) across January, March, September, and November of 2020 [11]. All colonies were validated as *P. tuahiniensis* by [11,12] using molecular diagnostic frameworks described in [9,13].

### RNA extraction and sequencing

Total RNA was extracted using Zymo Quick-DNA/RNA Miniprep Plus Kit (Zymo Research, CAT R1057) according to the manufacturer’s instructions. RNA integrity was assessed visually on a 1.5% non-denaturing agarose gel, and quantity was determined using a Qubit fluorometer (Therm Fisher Scientific, CAT Q33216). Library preparation and short-read sequencing was performed by Azenta Life Sciences. Strand-specific RNA sequencing libraries were prepared using NEBNext Ultra II Directional RNA Library Prep Kit (New England Biolabs, CAT 7490) with the poly(A) mRNA magnetic isolation workflow for Illumina following the manufacturer’s instructions. Libraries were sequenced on an Illumina HiSeq 4000 platform using a 2×150bp Paired End (PE) configuration.

### Transcriptome assembly

Raw RNA sequencing data quality was assessed with FastQC v0.12.1 (RRID:SCR_014583) [14] and summarized with MultiQC v1.14 (RRID:SCR_014982) [15]. Low-quality sequences and adapter contamination were removed using fastp v0.23.1 (RRID:SCR_016962) [16] with the following parameters:

--detect_adapter_for_pe,
--trim_poly_g,
--trim_poly_x,
--trim_front1 15,
--trim_front2 15.

To generate a comprehensive transcript database for downstream gene prediction, genome-guided transcriptome assembly was completed by aligning trimmed reads to the *Pocillopora meandrina* reference genome [17] using HISAT2 v2.2.1 (RRID:SCR_015530) [18]. The *P. tuahiniansis* transcriptome was then assembled with Trinity v2.15.2 (RRID:SCR_013048) [19] using the sorted BAM alignments. The resulting transcript structures were annotated using the Program to Assemble Spliced Alignments (PASA) pipeline v2.5.3 (RRID:SCR_014656) [20,21].

### DNA sequencing

High-molecular weight (HMW) genomic DNA extraction, library preparation, and long-read sequencing was done at the Genomics and Bioinformatics Center at Brigham Young University. HMW DNA was extracted from a frozen coral tissue fragment using the Qiagen Genomic Tip protocol and buffers (Qiagen Cat 10223). The sample was then ethanol precipitated post-elution, stored at −20°C overnight, and centrifuged for 30 mins at 14,000g the following day. Ethanol was removed, and the DNA pellet was resuspended in low-EDTA Tris-EDTA buffer. DNA concentration, purity, and fragment size distribution were evaluated on an Agilent Femto Pulse System (Agilent Technologies) following the FP-1003-22-55 kb BAC separation method. Due to limited starting material recovered from the frozen fragment, genomic libraries were prepared using the PacBio Amplifi Library Prep protocol. This workflow uses a high-fidelity amplification step optimized for ultra-low starting yields to generate sufficient SMRTbell libraries while preserving long-read integrity. Libraries were constructed using the SMRTbell Prep Kit 3.0 (Pacific Biosciences). Sequencing was performed on a PacBio Sequel IIe platform to generate highly accurate (>Q20) circular consensus sequencing HiFi reads.

### Mitochondrial genome assembly

The mitochondrial genome was assembled using MitoHifi v2.2 (RRID:SCR_026369) [22] with the raw HiFi reads as input. The mitochondrial genome for *Pocillopora damicornis* (GenBank accession EF526302.1) was used as a seed mitochondrial genome for MitoHiFi with the flag −o 5 (invertebrate genetic code).

### Nuclear genome assembly

Prior to assembly, k-mer frequencies were evaluated using Jellyfish v2.2.10 (RRID:SCR_005491) [23]. Using the k-mer distribution generated, nuclear genome size and heterozygosity was estimated using GenomeScope2 v2.0 (k=31; RRID:SCR_017014) [24]. HiFi reads were assembled *de novo* using Hifiasm v0.16.0 (RRID:SCR_021069) [25] with the following parameters: -primary, -s 55. Putative haplotigs were purged using Hifiasm’s internal purge_dups pipeline. To bioinformatically separate the host genome from endosymbiotic, microbial, and adapter sequence contamination, the primary assembly was screened using NCBI’s Foreign Contamination Screen (FCS-GX v0.5.5) [26]. Contigs flagged as contaminants (including Symbiodiniaceae and bacterial sequences) were removed prior to host genome scaffolding. The remaining contigs were compared to the mitochondrial genome via BLASTn v2.15.0 (RRID:SCR_001598) [27]; any contigs with >1000 bit score hit to the mitochondrial sequences were removed. Scaffolding of the primary assembly was done with nt-links v1.3.11 [28] with the following parameters: -g 100, -rounds 5, -gap_fill. The assembly was polished with Racon v1.5.0 (RRID:SCR_017642) [29]. After polishing, funannotate v1.8.13 (RRID:SCR_023039) was used to remove duplicate contigs and those shorter than 500 bp [30]. Assembly quality statistics were determined using BUSCO v5.8.2 with the metazoa_odb10 database (RRID:SCR_015008) [31,32] and Quast v5.3.0 (RRID:SCR_001228) [33].

### Functional and structural annotation

To identify and mask transposable elements (TEs) and repetitive content, the assembled genome was analyzed with RepeatModeler2 v2.0.6 (RRID:SCR_015027) [34] to create a *de novo l*ibrary of consensus repetitive elements. The assembly was soft-masked with this custom library using RepeatMasker v4.1.5 (RRID:SCR_012954) [35].

Gene prediction was performed using BRAKER3 v3.0.8 (RRID:SCR_018964) [36] utilizing RNA-seq and protein homology evidence [37]. Trimmed RNA-seq reads (processed as described above in the Transcriptome assembly section) were aligned to the soft-masked *P. tuahiniensis* genome using Hisat v2.2.1 (RRID:SCR_015530) [18] with the parameter -rna_strandness RF. The resulting alignments were sorted and merged using samtools v1.18 (RRID:SCR_002105) [38] to serve as transcriptional evidence. For protein homology, evidence was compiled from the following sources: PASA-derived protein sequences generated from the *de novo* transcriptome (see above), orthologous protein sequences from closely related species (*Pocillopora damicornis* from Panama [39]; *Pocillopora verrucosa* from the Red Sea [40]; *Pocillopora acuta* from Hawai’i [17]; *Pocillopora meandrina* from Hawai’i [17]), metazoan protein sequences retrieved from OrthoDB v12 (RRID:SCR_011980) [32] following recommended BRAKER workflows [36,41,42]. Although recent revisionary systematics show that some of these previously published assemblies represent reclassified species (see Table 1; [5,43,44]), these congeneric datasets still provide robust, high identity *Pocillopora* protein evidence for gene prediction in *P. tuahiniensis*. BRAKER3 was executed using the merged BAM file and protein database as input alongside the soft-masked genome assembly with the parameters: -busco_lineage=metazoa_odb10, -species=Pocillopora_tuahiniensis, -gff3 [36–38,41,42,45–56]. Untranslated regions (UTRs) were added with the BRAKER3 script stringtie2utr.py. Non-coding RNA structural annotation was further supplemented using tRNAscan-SE v2.0.12 (RRID:SCR_008637) [57] to identify transfer RNAs (tRNAs) and Barrnap v0.9 [58] to predict ribosomal RNAs (rRNAs).

**Table 1.** Summary statistics for the *Pocillopora tuahinensis* genome assembly and comparison with other *Pocillopora* assemblies.

| **Statistic** | ***P. tuahinensis*** | ***P. meandrina*** | ***P. acuta* (Hawai'i)** | ***P. acuta* (Indonesia)** | ***P. damicornis*** | ***P. verrucosa*** | ***P.* cf *effusa*** |
|---|---|---|---|---|---|---|---|
| Estimated genome size (Mb) | 288.9 | 349 | 353 | 325 | 349 | 407 | 315 |
| Assembled genome size (Mb) | 355 | 376 | 408 | 352 | 234 | 379 | 347 |
| Number of contigs | 1,584 | 212 | 474 | 196,891 | 53,036 | 25,605 | 252 |
| Contig N50 (kb) | 568.7 | 10,024.6 | 5,167.3 | 0.17 | 25.9 | 75.7 | 4,753.9 |
| Repeat content (%) | 39.00 | N/A | N/A | 15.28 | N/AN/A | 41.22 | 36.67 |
| GC content (%) | 38.00 | 38.03 | 38.11 | 37.84 | N/A | N/A | N/A |
| Protein-coding genes | 27,081 | 31,841 | 33,730 | 36,150 | 26,077 | 27,439 | 32,095 |
| Location | Mo’orea, French Polynesia | Kāne'ohe Bay, O'ahu, Hawai'i | Kāne'ohe Bay, O'ahu, Hawai'i | Lombok, Indonesia | Saboga Island, Panama | Al Fahal, Saudi Arabia | Mo’orea, French Polynesia |
| Accession | PRJNA1496434 | http://cyanophora.rutgers.edu/Pocillopora_meandrina/ | http://cyanophora.rutgers.edu/Pocillopora_acuta/ | http://ihpe.univ-perp.fr/acces-aux-donnees/ | PRJNA454489 | http://pver.reefgenomics.org/ | https://www.genoscope.cns.fr/corals/genomes.html |
| Taxonomic notes | Validated in [11] | Not formally validated | Not formally validated; sequenced individual was a triploid [17] | Re-evaluated as a distinct, mis-identified lineage; likely an undescribed species or resurrected nominal taxon [5] | Identified as *P. grandis* [5] or *P. capitata* [44] | Identified as *P. favosa* [43] | Validated in [64]; lacks a formal taxonomic description |
| Citation | This study | [17] | [17] | [62] | [39] | [40] | [63] |

The predicted protein-coding genes were functionally annotated using InterProScan v5.73-104.0 (RRID:SCR_005829) [59] and EggNOG-mapper v2.1.9 (RRID:SCR_021165) [60,61]. These functional datasets were synthesized alongside searches against the UniProtKB/Swiss-Prot database with funannotate v1.8.13 (RRID:SCR_023039) [30] to assign the final consensus product descriptions.

## Results

### Mitochondrial genome assembly

The mitochondrial genome was successfully assembled, yielding two mitochondrial contigs (ptg000010l and ptg000015l). Although neither contig showed evidence of circularization, all other assembly steps were successful. The assembly pipeline selected ptg000015l as the final representative mitogenome. The completed mitochondrial genome (ptg000015l) was 15,614 bp in length with a GC content of 31.02%. Structural annotation identified 12 protein coding genes, three tRNA coding genes, and two rRNA coding genes.

### Genome assembly

The genome was sequenced from a single *Pocillopora tuahiniensis* colony from Mo’orea, French Polynesia. A total of 54,955,182,557 bp spanning 12,313,988 HiFi reads were obtained, with a mean read length of 4,460 bp. Genome profiling via a k-mer approach (k=31, p=2) predicted a 288.9 Mbp haploid genome with 84.6% unique content, 1.37% heterozygosity, and a sequencing error rate of 0.42% (Figure 2).

**Figure 2.**
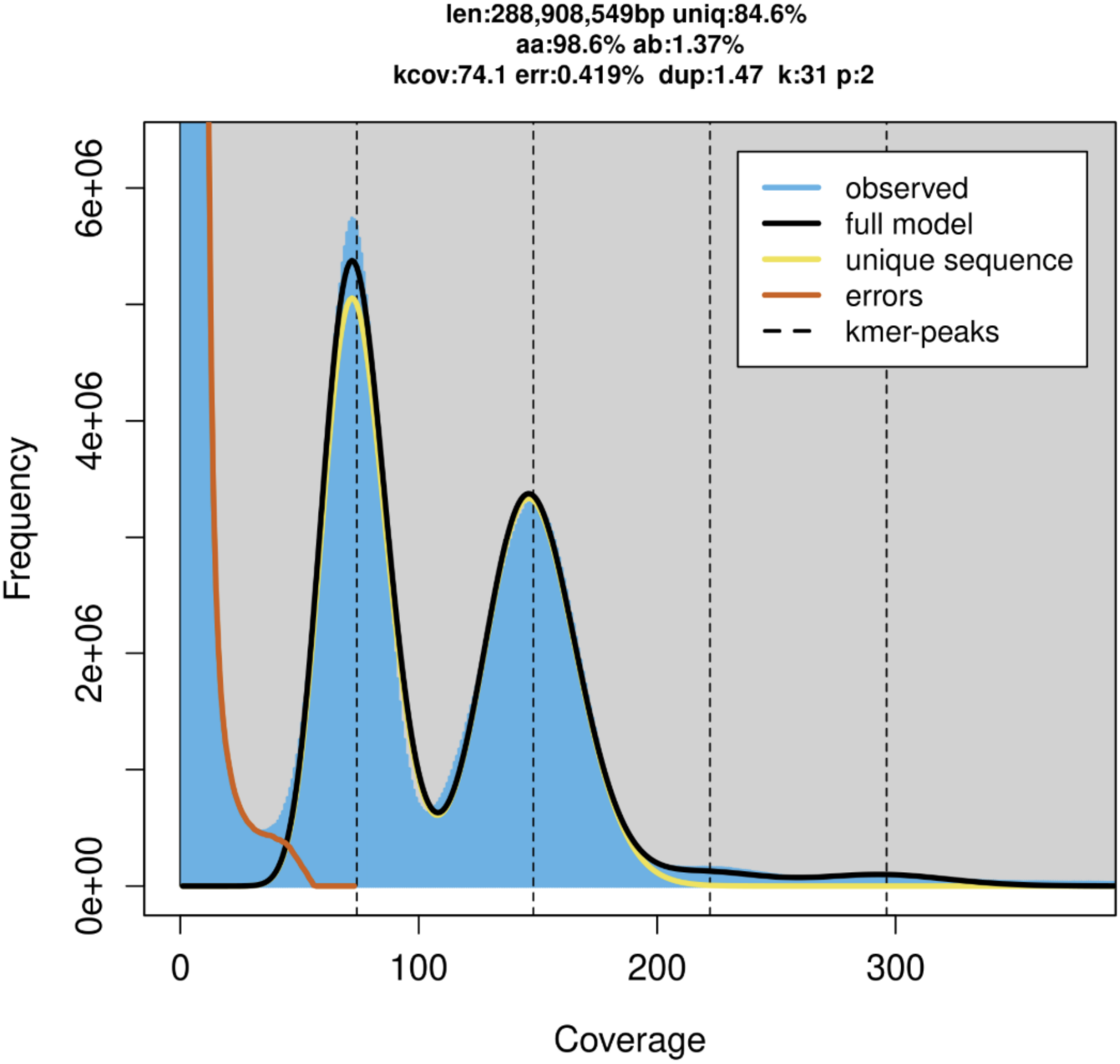
K-mer multiplicity plot and estimates of genome size and heterozygosity from GenomeScope 2.0

Following contamination removal, genome assembly and scaffolding, and repeat masking, the final genome assembly was 355,795,526 bp in length, consisting of 1,584 contigs with a GC content of 38.00% (Table 1). The assembly demonstrated a high continuity, yielding a contig N50 of 568,742 bp, and a maximum longest contig of 2,453,979 bp (Table 1).

### Structural and functional annotation

Annotation of the repeat content of the *P. tuahiniensis* genome found 39.00% of the genome to be repetitive (Table 2), comparable to repeat content observed in other *Pocillopora* species (Table 1). The majority of the repeat content was unclassified (27.09%; Table 2).

**Table 2.** Summary of repeat content for *Pocillopora tuahiniensis*.

| **Element Category** | **Number of Elements** | **Length (bp)** | **% of Genome** |
|---|---|---|---|
| Retroelements | 76,359 | 25,427,271 | 7.15% |
| SINES | 7,724 | 1,349,643 | 0.38% |
| LINES | 51,369 | 16,502,788 | 4.64% |
| CRE/SLACS | 158 | 131,744 | 0.04% |
| L2/CR1/Rex | 24,682 | 8,243,838 | 2.32% |
| R2/R4/NeSL | 343 | 146,397 | 0.04% |
| RTE/Bov-B | 1,267 | 894,013 | 0.25% |
| LTR elements | 17,266 | 7,574,840 | 2.13% |
| BEL/Pao | 2,683 | 2,248,731 | 0.63% |
| Gypsy/DIRS1 | 8,065 | 3,895,753 | 1.09% |
| DNA Transposons | 24,808 | 10,522,405 | 2.96% |
| hobo-Activator | 2,767 | 840,313 | 0.24% |
| Tc1-IS630-Pogo | 3,566 | 906,540 | 0.25% |
| PiggyBac | 214 | 174,674 | 0.05% |
| Tourist/Harbinger | 1,710 | 757,232 | 0.21% |
| Other | 78 | 27,605 | 0.01% |
| Rolling-circles | 2,528 | 1,787,419 | 0.50% |
| Small RNA | 8,299 | 1,602,900 | 0.45% |
| Simple repeats | 52,911 | 2,511,479 | 0.71% |
| Low complexity | 9,818 | 515,470 | 0.14% |
| Unclassified repeats | 326,450 | 96,380,155 | 27.09% |
| **Total Bases Masked** | – | **138,747,099** | **39.00%** |

Integration of the *ab initio* gene predictions from BRAKER3, homology-based protein evidence, and a stranded RNA-seq dataset identified a total of 27,081 protein-coding genes encoding 32,520 distinct transcripts in the *P. tuahiniensis* genome (Table 3). Of the 27,081 genes, 20,912 unique genes (25,422 total transcripts; ∼77.2% of gene models) received functional assignments from the queried databases. On average, protein-coding genes were 5,402 bp in length and encoded proteins averaged 502 amino acids (aa) (Table 3). The predicted gene models demonstrated high structural contiguity, capturing a total of 244,088 exons and 211,558 introns (Table 3). This structural architecture corresponded to averages of 8 exons and 7 introns per gene, with mean exon and intron lengths of 201 and 665 bp, respectively (Table 3). A total of 19,697 3’ UTRs and 23,066 5’ UTRs were also identified with a mean 3’ and 5’ UTR length of 548 and 247 bp, respectively (Table 3). In addition to protein-coding loci, structural annotation resolved rRNAs and tRNAs (Table 3). A total of 127 rRNA genes were identified across the *P. tuahiniensis* genome (Table 3), including 5S, 5.8S, 18S, and 28S loci. A total of 3,897 candidate tRNAs were identified in the final assembly. Filtering out 1,718 predicted tRNA pseudogenes yielded 2,179 high-confidence tRNAs (Table 3).

**Table 3.** Summary statistics for *Pocillopora tuahiniensis* genome annotation.

| **Structural annotation** |  |
|---|---|
| **Protein-coding genes** | 27,081 |
| Average gene length (bp) | 5,402 |
| Average protein length (aa) | 502 |
| **Exons** | 244,088 |
| Average number of exons per gene | 8 |
| Average exon length (bp) | 201 |
| **Introns** | 211,558 |
| Average number of introns per gene | 7 |
| Average intron length (bp) | 665 |
| **3’ UTRs** | 19,697 |
| Average 3’ UTR length (bp) | 548 |
| **5’ UTRs** | 23,066 |
| Average 5’ UTR length (bp) | 247 |
| **Transfer RNAs (tRNAs)** | 2,179 |
| Average tRNA length (bp) | 74 |
| **Ribosomal RNAs (rRNAs)** | 127 |
| Average rRNA length (bp) | 710 |

## Data validation and quality control

The final assembly of the *P. tuahiniensis* genome was 356 Mb in size and exhibited high benchmark completeness, scoring ∼97.2% complete BUSCOs against the metazoa_odb10 lineage dataset (n=954; 91.1% single, 5.1% duplicated, 1.0% fragmented, 2.7% missing; Figure 3). This level of completeness is comparable to previously published *Pocillopora* assemblies [17,39,40,62,63] (Figure 3). Although recent taxonomic revisions have updated species designations for several published *Pocillopora* assemblies [5,43,44] (see Table 1), these genomes still represent individual species and serve as valuable comparative standards. Assembly accuracy and gene model support were further validated by aligning trimmed RNA-seq reads to the final assembly, yielding an average mapping rate of 69.4%.

**Figure 3.**
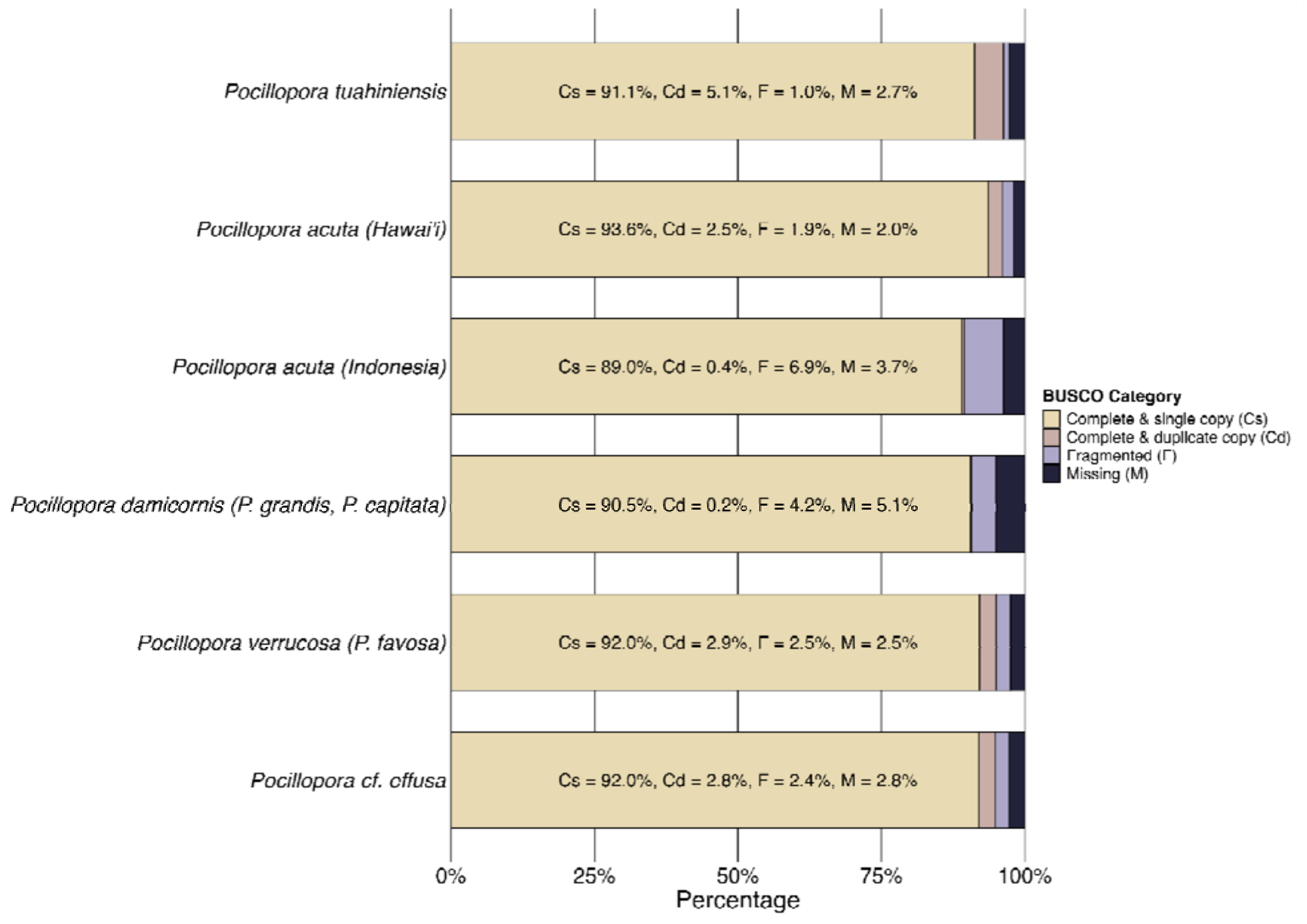
BUSCO completeness across *Pocillopora* genome assemblies. See Table 1 for citations of each genome and species clarifications.

## Reuse potential

The genome assembly and annotation here represents the first high-quality genomic resource for *Pocillopora tuahiniensis*. As an ecologically important yet morphologically cryptic species [7,8], *P. tuahiniensis* poses significant challenges for species identification and ecological tracking [7,9]. Thus, this high-continuity genome serves as an important biological resource to resolve taxonomic ambiguities, enabling researchers to further delineate species boundaries and monitor population dynamics [5,6]. Beyond resolving cryptic diversity, this resource opens new avenues to investigate *Pocillopora* gene function and general biology. Ultimately, the genome assembly and annotation presented here will provide an important resource to the coral and wider scientific community.

## Data availability

Raw PacBio HiFi reads, genome assembly, and RNAseq reads are available at PRJNA1496434. Genome fasta, feature files, and functional annotations can be found on Zenodo (DOI: 10.5281/zenodo.22083074). Code to reproduce the analyses can be found at https://github.com/hputnam/Ptuahiniensis_genome.

## List of abbreviations

aa: amino acids
BAM: binary alignment map
bp: base pair
BUSCO: Benchmarking Universal Single-Copy Orthologs
DNA: deoxyribonucleic acid
HMW: high molecular weight
kb: kilobase (1,000 bp)
LINE: long interspersed nuclear elements
LTR: long terminal repeat
Mbp: megabase pair (1,000,000 bp)
mRNA: messenger RNA
NCBI: National Center for Biotechnology Information
RNA: ribonucleic acid
rRNA: ribosomal RNA
SINE: short interspersed nuclear element
TE: transposable element
tRNA: transfer RNA.

## Declarations

### Ethical approval

Samples were exported under CITES FR2398700017-E.

### Consent for publication

Not applicable.

### Author contributions

JA: Formal Analysis, Writing (Original Draft), Data Curation, Visualization, Methodology; Validation

SJW: Formal Analysis, Writing (Edits), Data Curation, Methodology

SBR: Funding Acquisition, Conceptualization, Data Curation, Writing (Edits), Resources

HMP: Formal Analysis, Funding Acquisition, Conceptualization, Data Curation, Writing (Edits), Project Administration, Resources

## Acknowledgements

We thank the UC Berkeley Gump South Pacific Research Station for logistical support and facility space. We thank the E5 field team for field support, as well as Zoe Dellaert and Kristina Terpis for laboratory support. The computational resources for this work were provided by the Unity Research Computing Platform, a multi-institutional cluster managed by UMass Amherst, the University of Rhode Island, and UMass Dartmouth. Research was completed under permits issued by the French Polynesian Government (Délégation à la Recherche) and the Haut-commissariat de la République en Polynésie Française (DTRT) (Protocole d’Accueil 2005--2023) and CITES FR2398700017-E. As guests, we recognize and give thanks for the land and water resources of Polynesia, in particular Mo’orea, and to the traditional owners of the land, both past and present. Māuruuru roa. With respect to the spelling of Tahitian words, we endeavored to follow the Te Fare Vāna’a transcription system that is adhered to by a large segment of the Tahitian community, but also recognize other community members follow the Raapoto transcription system where the island name of Moorea is, for example, spelled without the ’eta (i.e., Moorea).

